# Reliable automated tractometry of vertical occipital fasciculus sub-bundles

**DOI:** 10.64898/2026.12.16.774611

**Authors:** John Kruper, Noah C. Benson, Matteo Visconti di Oleggio Castello, An T. Vu, Oleksandr Khegai, Erica Walker, Alexander Beckett, David Feinberg, Jonathan Winawer, Jason D. Yeatman, Hiromasa Takemura, Ariel Rokem

**Affiliations:** Division of Sensory and Cognitive Brain Mapping, Department of System Neuroscience, National Institute for Physiological Sciences, Okazaki, Aichi, Japan; Department of Psychology, University of Washington, Seattle, WA, USA; Krembil Centre for Neuroinformatics, Campbell Family Mental Health Research Institute, Centre for Addiction and Mental Health, Toronto, ON, Canada; Department of Psychiatry, University of Toronto, Toronto, ON, Canada; eScience Institute, University of Washington, Seattle, WA, USA; Department of Neuroscience, University of California, Berkeley, Berkeley, CA, USA; Department of Radiology and Biomedical Imaging, University of California, San Francisco, San Francisco, CA, USA; Northern California Institute for Research and Education, San Francisco, CA, USA; Department of Psychology and Center for Neural Science, New York University, New York, NY, USA; Graduate School of Education, Stanford University, Stanford, CA, USA; Division of Developmental Behavioral Pediatrics, Stanford University School of Medicine, Stanford, CA, USA; Department of Psychology, Stanford University, Stanford, CA, USA; Graduate Institute of Advanced Studies, The Graduate University for Advanced Studies (SOKENDAI), Shonan Village, Hayama, Kanagawa, Japan; Core for Spin Life Sciences, Okazaki Collaborative Platform, National Institutes of Natural Sciences, Okazaki, Aichi, Japan

**Keywords:** Tractometry, Tractography, Diffusion MRI, Visual System

## Abstract

We present an automated procedure to delineate the vertical occipital fasciculus (VOF) from human diffusion-weighted MRI data. The VOF is a major white matter tract connecting dorsal and ventral occipital cortex. Using three datasets (the Human Connectome Project, the Healthy Brain Network, and data from the UC Berkeley NextGen 7T scanner), we show that the VOF is a portion of a contiguous sheet of vertical fibers extending from the occipital pole to the arcuate fasciculus. We systematically and automatically divide this contiguous sheet into sub-bundles, and show that these sub-bundles are reliably delineated. Furthermore, they provide distinct information that is consistent across measurements. Finally, we show where sub-bundles have endpoints near retinotopically defined visual areas. The automatic procedure is implemented in the pyAFQ open-source tractometry software (https://tractometry.org/pyAFQ).

## 1 Introduction

Diffusion-weighted MRI (dMRI) enables investigations of white matter microstructure in living humans, shedding light on the role of the brain’s white matter in healthy brain function and its disorders (Mori & Zhang, 2006; Rokem et al., 2017; Wandell, 2016). Tractometry is a dMRI analysis method that focuses on quantifying white matter tissue properties (e.g., fractional anisotropy, FA) within major pathways (Gerig et al., 2004; Jones et al., 2005). By extracting a central tract core and applying distance-weighted sampling, tractometry minimizes partial volume effects and protocol dependency (Schilling et al., 2021; Yeatman et al., 2012). This approach provides high anatomical interpretability and robust test-retest reliability for major tracts, with several automated software packages currently available (Chandio et al., 2020a; Kruper, Richie-Halford, et al., 2025; Kruper et al., 2021; Lerma-Usabiaga et al., 2023; Yeatman et al., 2012; Yendiki et al., 2011).

The vertical occipital fasciculus (VOF) has attracted resurgent interest following its rediscovery through modern dMRI (Yeatman et al., 2013, 2014). Because the VOF connects dorsal and ventral visual cortices, which are involved in spatial and categorical information processing, respectively, its functional significance has been widely studied (Stefanidou et al., 2026; Takemura, Kruper, et al., 2024). However, the anatomy of the VOF poses major challenges for tractometry. Unlike typical tube-like major tracts, the VOF consists of superior–inferior streamlines that form a contiguous, sheet-like structure spanning the posterior-to-anterior occipital cortex. While this structural continuity is particularly evident in simpler marmoset brains, it remains consistent across primate species (Kaneko et al., 2020; Takemura, Kaneko, et al., 2024). This broad, sheet-like architecture violates the fundamental assumption of standard tractometry pipelines: the existence of a single dominant tract core. In addition, different tractometry studies target different portions of the VOF based on their specific research focus (e.g., Figure 1C, the posterior VOF in Takemura et al. (2016); Figure 1D, the anterior VOF in Yeatman et al. (2013)). This discrepancy hinders direct quantitative comparisons across studies.

**Figure 1:**
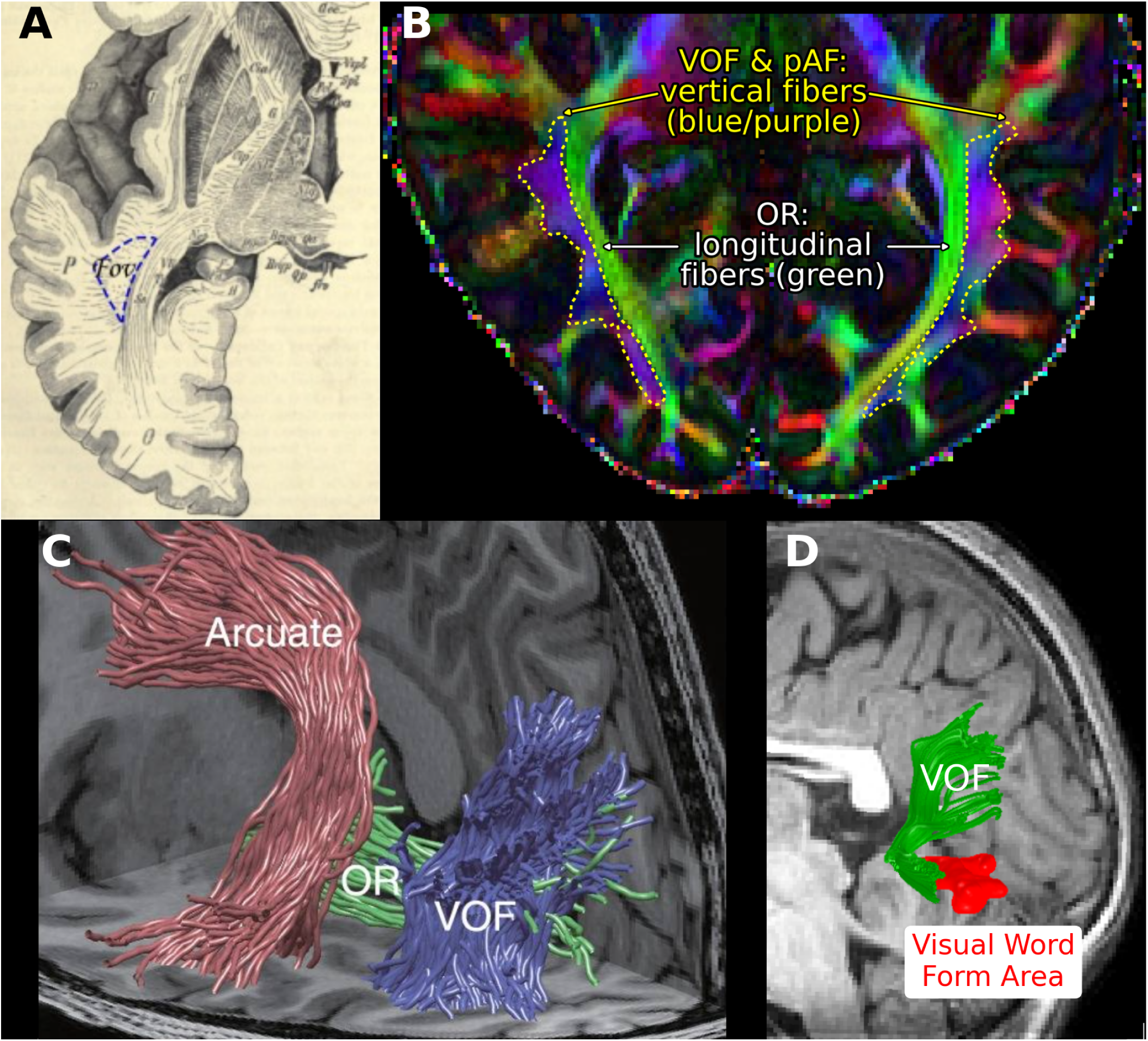
Competing VOF delineations. **(A)** Semischematic axial slice from a human brain [figure 21 from Obersteiner (1888), adapted from Yeatman et al. (2014)]. **(B)** An axial slice of the color fractional anisotropy (color FA; blue, vertical; green, longitudinal; red, medial/lateral) of a single subject (see Section 2.1.3 for details; optic radiations (OR), VOF, and posterior arcuate fasciculus (pAF) labeled). There is a contiguous sheet of vertical fibers in blue and purple just lateral to the OR in green. **(C)** VOF from Figure 2A of Takemura et al. (2016), focusing on the posterior portion. This figure panel is reproduced with permission from the Oxford University Press. **(D)** VOF from Supplementary Figure 1 of Yeatman et al. (2013), focusing on the anterior portion. Although the VOFs delineated in panels C and D both fall within this contiguous sheet, they are centered on different positions along its anterior-posterior extent, due to the different focuses of the two studies. This limits the comparability of findings across studies.

The goal of this paper is to propose a dedicated automated tractometry pipeline for the human VOF by subdividing it into multiple sub-bundles and estimating the tract core at the sub-bundle level. It also includes automated procedures for delineating the posterior arcuate and the early visual white matter, which abut the human VOF on its anterior and posterior sides, respectively, to form a larger contiguous sheet. We assessed the proposed automatic procedure by using it on a variety of datasets, ranging from state-of-the-art high-resolution, high-signal-to-noise data from the NexGen 7T scanner (Feinberg et al., 2023) to widely used public data (Alexander et al., 2017; Richie-Halford et al., 2022; Sotiropoulos et al., 2013). Subsequently, we quantify its reliability across repeated measurements, the specificity of the resulting sub-bundles, and evaluate cortical endpoints of VOF sub-bundles in relation to retinotopically defined visual areas. While accounting for all of the white matter in the VOF in its entire anterior-posterior extent, the resulting VOF sub-bundles are often more reliable in terms of their position and no less reliable in terms of their tract tissue properties, even while providing unique information about individual differences. To facilitate wide use of this approach, we made this automated procedure publicly available as part of the pyAFQ software (Kruper, Richie-Halford, et al., 2025).

## 2 Methods

### 2.1 Datasets

We used three datasets, each serving a distinct purpose: the Human Connectome Project (HCP), which provides high-quality test-retest measurements in healthy adults (Sotiropoulos et al., 2013); the Healthy Brain Network (HBN), which provides a large, heterogeneous pediatric sample acquired at multiple sites (Alexander et al., 2017; Richie-Halford et al., 2022); and high-resolution data from a single subject acquired using the NextGen 7T scanner at UC Berkeley (NG7T) (Feinberg et al., 2023).

#### 2.1.1 The Human Connectome Project

We processed the HCP test-retest measurements of 44 neurologically healthy subjects aged 22–35. The HCP acquisition has previously been described in detail in Sotiropoulos et al. (2013). Briefly, three diffusion-weighted shells were acquired — b ≈ 1,000 s/mm^2^, b ≈ 2,000 s/mm^2^, and b ≈ 3,000 s/mm^2^ — with the same repetition time (TR) of 5.5 s and echo time (TE) of 89 ms used in each. Within each shell, 90 non-collinear directions were acquired twice with inverse phase-encoding directions (LR and RL), and five non-diffusion-weighted acquisitions were selected, for a total of 190 data points per shell (Caruyer et al., 2013). The voxel size of the data was 1.25 × 1.25 × 1.25 mm^3^. Data were acquired using multislice echo planar imaging with multiband excitation on a 3T Siemens Skyra system modified for diffusion imaging with an SC72 gradient coil and upgraded gradient power supply (Gmax = 100 mT/m; ultimately Gmax = 97.4 mT/m after optimization for gradient duty cycle), with parallel reception via a 32-channel head coil.

We used data provided by HCP that had already been processed with the HCP minimal preprocessing pipelines, as described in Glasser et al. (2013). Briefly, the non-diffusion-weighted images (b0) were used to normalize intensity across the six acquisition series, and pairs of b0 images acquired with opposing phase encoding were then used to estimate and correct EPI distortions with the FSL “topup” tool (Andersson et al., 2003). Artifacts due to eddy currents and motion were corrected with the FSL “eddy” tool (Andersson & Sotiropoulos, 2016), and gradient spatial non-linearities were computed (Bammer et al., 2003). A spatial transform between the average b0 image and the T1-weighted data was calculated using a boundary-based registration approach (FSL FLIRT BBR and FreeSurfer’s “BBRegister” (Greve & Fischl, 2009)). Finally, the eddy-corrected data were transformed into 1.25 mm structural volume space in a single step, applying both the gradient nonlinearity correction and the T1w registration.

Of these 44 subjects, 22 also participated in the HCP 7T retinotopy experiment, which is described in Benson et al. (2018). Briefly, publicly released population receptive field (pRF) model solutions obtained by fitting the Compressive Spatial Summation model were used to estimate pRF polar angle, eccentricity, and size (Kay et al., 2013). Ten visual regions were manually delineated from these estimates by trained raters: V1, V2, and V3 (Benson et al., 2022), and V3A, V3B, hV4, VO1, VO2, LO-1, and IPS0 (Benson & Winawer, 2026).

#### 2.1.2 The Healthy Brain Network

We randomly selected 100 subjects from the HBN pediatric mental health study to evaluate our novel bundle recognition procedure (Alexander et al., 2017). HBN contains dMRI data from 1651 subjects aged 5–21. The acquisitions and preprocessing steps have been detailed elsewhere (Alexander et al., 2017; Richie-Halford et al., 2022). Briefly, the data were collected using 3T Siemens scanners at three sites in the New York area. The voxel size was 1.8 × 1.8 × 1.8 mm^3^. 64 non-collinear directions measured for two shells at b ≈ 1000 s/mm^2^ and b ≈ 2000 s/mm^2^. At one of the sites, some scans used different pulse sequences, resulting in two shells with b ≈ 1500 s/mm^2^ and b ≈ 3000 s/mm^2^.

Preprocessing was performed using QSIprep (Cieslak et al., 2021; Gorgolewski et al., 2011; Richie-Halford et al., 2022). Briefly, this included MP-PCA denoising, B1 bias field correction, and intensity normalization across scans, followed by FSL’s eddy for head motion, eddy current, and outlier correction, with susceptibility distortion estimated from reversed phase-encode b0 image pairs (Andersson & Sotiropoulos, 2016; Andersson et al., 2003, 2016; Reuter et al., 2010; Tustison et al., 2010; Veraart et al., 2016).

For this study, we split the dMRI data acquired from the HBN subjects in half by their b-vectors in order to test reliability. Each split shares the same b ≤ 50 s/mm^2^ scans and T1w scans, because there is only one of each. Remaining scans were grouped into their respective shells and partitioned independently. Within a shell, the partitioning scheme was as follows. First, gradient directions were normalized to unit length and the matrix of pairwise dot products was computed. An arbitrary direction, the direction corresponding to the b-vector that appears first in the file, was used to seed the first split. The direction least similar to it seeded the second split. The remaining directions were then assigned greedily: at each step, the split currently containing fewer directions was extended by the unassigned direction whose largest dot product with that split’s existing members was smallest.

#### 2.1.3 NextGen 7T (NG7T)

We used data from a single subject collected on the NextGen 7T (NG7T) system at UC Berkeley (Siemens Healthcare) with the peripheral nerve stimulation-optimized Impulse head gradient coil (Vu et al., 2025). The NG7T achieves a *G*_max_ of 200 mT/m and a maximum slew rate of 900 T/m/s. We used an 8-channel pTx, 64-channel Rx head array. dMRI data were acquired with the C2P multi-band echo planar imaging sequence provided by the Center for Magnetic Resonance Research, University of Minnesota (Auerbach et al., 2013; Moeller et al., 2010), and a fast low-angle excitation echo-planar technique reference scan for motion robustness (Polimeni et al., 2016). The dMRI data acquisition protocol used 0.9 mm isotropic voxel size, 152–156 axial slices, GRAPPA = 3, multiband factor = 2, partial Fourier = 6/8, and TR ≈ 5500 ms. The diffusion encoding gradient rise-time was reduced from 16 *µ*s/(mT/m) to 6 *µ*s/(mT/m).

We preprocessed the data using QSIPrep version 26 and default parameters (Cieslak et al., 2021). Briefly, FSL used opposite phase-encoding directions to perform Phase Encoding POLARity (PEPOLAR) Distortion Correction and eddy/motion correction (Jenkinson et al., 2012; Jezzard & Balaban, 1995; S. M. Smith et al., 2004). Next, QSIprep performed MP-PCA denoising (Veraart et al., 2016) and coregistration to the T1w image (Avants et al., 2008).

To delineate visual regions in the NG7T participant, we used retinotopic mapping data (Hansen et al., 2007) collected in a separate session on a 3T Siemens Tim Trio scanner at the Henry H. Wheeler, Jr. Brain Imaging Center, UC Berkeley. The retinotopic localizer consisted of four 9-minute runs. In two runs, wedges were used to determine visual angle. In the other two runs, rings were used to determine eccentricity. As in Hansen et al. (2007), each wedge and ring turned on and off following an independent

### 2.2 pyAFQ Processing

m-sequence, and the participant maintained fixation on a central point throughout each run. Visual angle and eccentricity maps were projected onto the participant’s FreeSurfer cortical surface. Ten visual regions (V1, V2, V3, hV4, VO1, VO2, V3A, V3B, IPS0, and LO1) were manually delineated by a trained rater (N.C.B.), following the same criteria applied to the HCP participants.

### 2.2 pyAFQ Processing

pyAFQ was used to perform model fitting, tractography, registration, bundle recognition, and tractometry (Kruper, Richie-Halford, et al., 2025; Kruper et al., 2021). pyAFQ relies on Diffusion Imaging in Python (DIPY) to run many of the underlying algorithms (Garyfallidis et al., 2014). When run with default parameters, pyAFQ uses SynthSeg to generate a brain mask and the 3-tissue maps (Billot, Greve, et al., 2023; Billot, Magdamo, et al., 2023). Then it fits constrained spherical deconvolution (CSD) for tractography and diffusion tensor imaging (DTI) to generate FA and mean diffusivity (MD) maps (Basser et al., 1994; Neto Henriques, 2018; Tournier et al., 2007). Asymmetric filtering is applied to the CSD fit before running tractography (Poirier & Descoteaux, 2024; Renauld et al., 2026).

Tractography is seeded in a band that is a single voxel wide and is interior to the white matter-gray matter interface (GWI) defined by the 3-tissue maps. 10 million seeds are randomly placed in this band. Each seed produces multiple streamlines depending on the number of peaks in its corresponding orientation distribution function. Streamline propagation is probabilistic with a maximum turning angle of 30 degrees and a step size of 0.5 mm. Streamlines less than 20 mm or more than 500 mm in length are removed. Tractography is constrained to the white matter (R. E. Smith et al., 2012). Tractography is multi-threaded and just-in-time compiled using Numba (Lam et al., 2015). It is performed in batches and saved to the TRX file format (Rheault et al., 2022).

Before bundle recognition, a registration is calculated to the Montreal Neurological Institute (MNI) template (Fonov et al., 2009), and ROIs are transformed from this template space to the subject space. The registration uses the Symmetric Normalization (SyN) algorithm to register the MNI and subject T1w (Avants et al., 2008), as implemented in DIPY (Garyfallidis et al., 2014). Bundle recognition proceeds as a series of filtering steps, described in previous pyAFQ papers (Kruper, Richie-Halford, et al., 2025; Kruper et al., 2021). The novel VOF, posterior arcuate (pAF), and temporo-parietal fasciculus (TP) recognition pipelines are described below. Then, pyAFQ uses tractometry to generate tract profiles. Briefly, a tract profile is a tissue property, such as FA or MD, sampled at evenly spaced nodes along the core of a bundle, where each node’s value is a Gaussian-weighted average over nearby streamlines, as described in Yeatman et al. (2012). Tract profiles are created for all combinations of bundles and tissue properties. The recognized bundles are visualized with Fury (Garyfallidis et al., 2021), and their endpoints are visualized using neuropythy (GitHub: noahbenson/neuropythy; Benson & Winawer, 2018) and K3D-Jupyter (GitHub: K3D-tools/K3D-jupyter; Trzęsiok et al., 2026).

For each dataset, we made slight changes to the pyAFQ default parameters to improve reconstructions. In the NG7T dataset, we used 100 million seeds instead of 10 million to account for the higher resolution. In the HCP dataset, we used the brain mask and 3-tissue maps from FreeSurfer instead of SynthSeg (Fischl, 2012). In HBN, we used a combination of neural networks to generate the 3-tissue maps. This was done to avoid a bundle recognition failure common in the HBN dataset: in scans with low QC, the external capsule can be difficult to track, which in turn can cause tracking of the inferior fronto-occipital fasciculus (IFOF) to fail. This problem is exacerbated when we split the HBN data in half, reducing angular resolution. To ameliorate this, we used three neural networks: a MultiAxial network (Birnbaum et al., 2025), the SynthSeg network described above, and Brainchop (Masoud et al., 2023). Then, we merged the resulting 3-tissue maps voxel-wise: for each voxel, the white matter estimate was taken as the maximum of the two white matter estimates being merged, and the cerebrospinal fluid (CSF) and gray matter estimates were both taken from whichever of the two sources had the larger gray matter estimate at that voxel. The chosen CSF and gray matter estimates were then rescaled so that, together with the merged white matter estimate, they summed to one. This merging procedure was applied twice in sequence to combine all three networks’ outputs into a single set of tissue maps. Overall, this produces liberal white matter estimates, which made it possible to track through the external capsule in a higher proportion of HBN subjects. Finally, we use asymmetrically filtered multi-shell multi-tissue CSD for tractography instead of single-shell single-tissue CSD for the HBN subjects (Jeurissen et al., 2014; Poirier & Descoteaux, 2024).

### 2.3 Novel Bundle Recognition Procedure

In the pyAFQ approach, bundle recognition filters each streamline from a whole-brain tractogram using a series of criteria. These are the initial steps of the novel fully automated VOF recognition procedure: (1) streamlines must exceed 30 mm in length; (2) streamlines must have endpoints separated by more than 25 mm; (3) streamlines must avoid crossing the midline; (4) streamlines must be principally vertical in orientation (Yeatman et al., 2014). A bundle is considered principally vertical if it meets two criteria. First, the displacement between the start and end points of the middle streamline must be greater along the inferior/superior axis than along either of the other two axes. Second, for each step within the streamline, we determine which axis accounts for the majority of that step, and the majority of steps must likewise occur along the inferior/superior axis. By default, this second criterion considers only the middle 60% of steps within the bundle, allowing the first and last 20% of steps to vary along axes other than the inferior/superior axis.

Next, we consider specific anatomical constraints. We drew 7 ROIs in MNI space for each hemisphere, which are automatically transformed into each subject’s space. By default, this uses the transformation calculated using SyN (see above). Streamlines must have one endpoint in a broad ROI covering the ventral visual stream and the other endpoint in an ROI broadly covering the dorsal visual stream. They must pass through two axial waypoint planes transformed from MNI space, at *z* = +9 mm and *z* = −3 mm, each limited to the ipsilateral hemisphere posterior to *y* = −10 mm, mimicking ROIs placed at the dorsal edge of hV4 in Takemura et al. (2016). They must avoid three ROIs: one in the cerebellum, which can be a problem in datasets with low resolution; another in the temporal lobe; and a third in a far lateral portion of the parietal lobe.

Streamlines must not overlap with the pAF. To enforce this, we first count, for each voxel, how many pAF streamlines pass through it. Voxels containing more than five percent of the maximum voxel count are marked as pAF territory. Both streamlines and marked voxels are then projected onto the sagittal plane. Each candidate streamline is resampled to 100 nodes, and it passes this criterion only if fewer than 20 of its nodes fall within marked voxels.

Streamlines must also lie posterior to the pAF. To check this, we compute a pAF core streamline, defined as the node-wise median of all pAF streamlines (each resampled to 100 nodes). Every node of the candidate streamline must be posterior to all pAF core nodes within 10 mm.

The remaining streamlines are divided into three sub-bundles, named anterior VOF (aVOF), posterior VOF (pVOF), and early visual white matter (EV). This is done using reference clusters from the O’Donnell Research Group (ORG) 800 atlas (Zhang et al., 2018). Distances between streamlines and reference clusters are calculated using the procedure outlined in O’Donnell and Westin (2007) and code provided by SlicerDMRI (Norton et al., 2017; Zhang et al., 2020). In this step, all streamlines are assigned to one of these sub-bundles; none are filtered out. Using the ORG800 atlas (Zhang et al., 2018), aVOF is defined using clusters 8, 19, 22, and 26; pVOF is defined using clusters 73 and 85; EV is defined using cluster 79.

Further filtering occurs for each sub-bundle. aVOF and pVOF streamlines must be lateral to the Optic Radiation, using the same procedure as described for the pAF, excluding the node-thresholding step (i.e., only the core-streamline distance check is applied, not the overlap-based voxel criterion). EV must be anterior to the Optic Radiation only at its closest point. In each cluster, automated fiber quantification (AFQ) cleaning (Yeatman et al., 2012) is applied to streamline orientations for 5 rounds, with a distance threshold of 4*σ* and a length threshold of 2*σ*. This iteratively removes streamlines whose nodes deviate from the bundle’s mean orientation by more than 4*σ*, or that are more than 2*σ* shorter than the mean. Unlike typical AFQ cleaning, which removes overly long streamlines, we remove short ones to eliminate superficial white matter streamlines. Only the middle 60% of nodes are considered. The same cleaning with the same parameters is applied to streamline positions after the orientation cleaning, with one exception: in orientation cleaning, we assign streamline nodes to the centroid using bundle analytics (BUAN) from Chandio et al. (2020b), where nodes are assigned to groups of spatially nearby nodes; in distance cleaning, we use the traditional AFQ assignment from Yeatman et al. (2012), where nodes are grouped according to their position along a streamline. The entire process is visualized in Figure 2.

**Figure 2:**
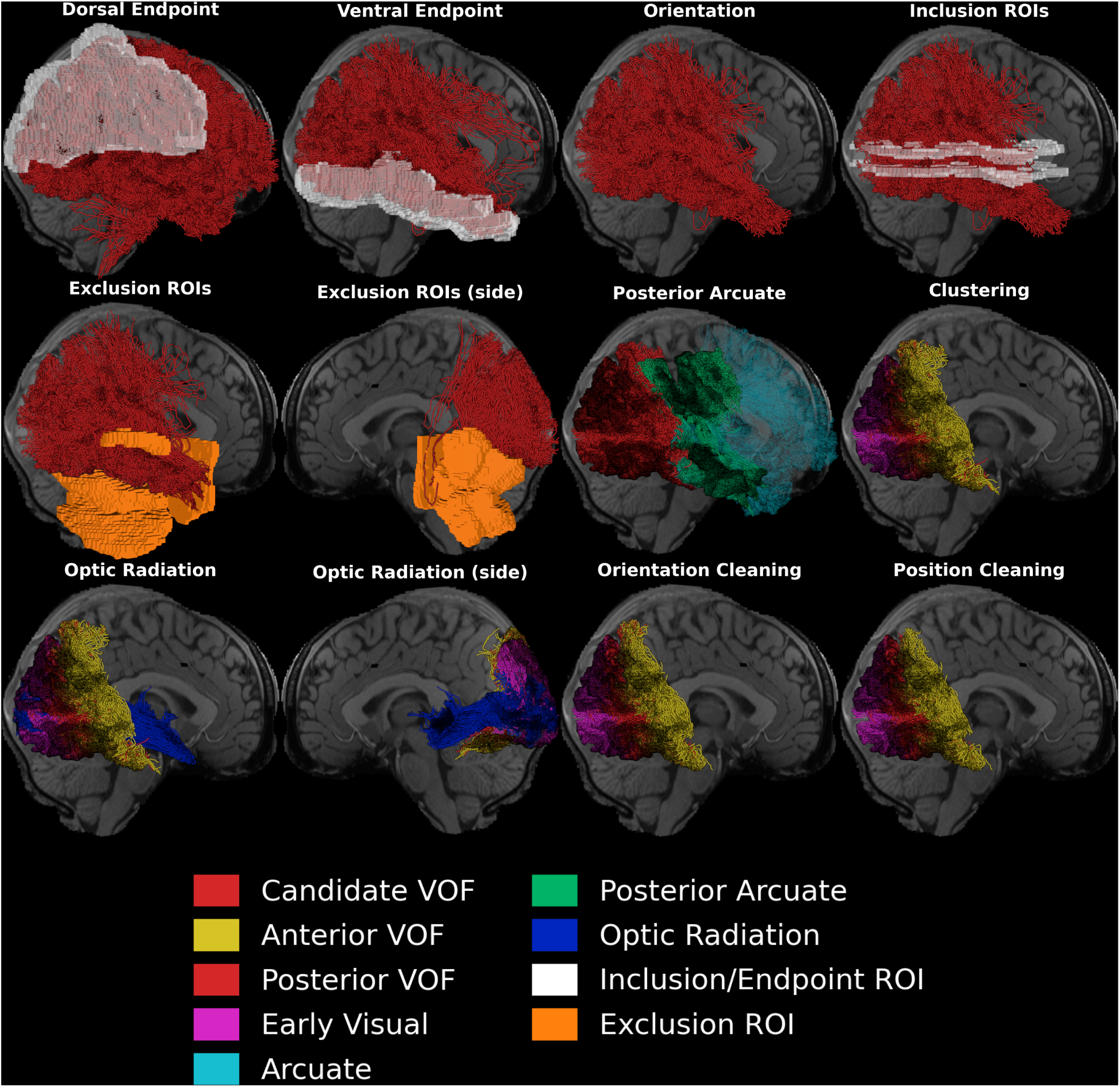
VOF delineation pipeline in a single HCP subject. Each panel shows the streamlines that remain after a successive filtering step, overlaid on a sagittal T1w slice. Red streamlines depict candidates for the VOF in each step, whereas streamlines with other colors depict those recognized as specific bundles (see legend at the bottom of the figure). Three initial filtering steps (streamline length, distance between endpoints, and midline crossing) are not shown because their visualizations are uninformative.

The pAF is recognized using a related set of criteria. As with the VOF, streamlines must exceed 30 mm in length and must not cross the midline. Each streamline must additionally pass through an inclusion ROI oriented parallel to the axial plane and positioned 15 mm inferior to the terminus of the Sylvian fissure. They must travel between two broad endpoint ROIs: one in the inferior temporal cortex and one in the parietal cortex. These were modified from the Automated Anatomical Labelling Atlas 3 (Rolls et al., 2020). Streamlines are excluded if they pass through any of four additional planar ROIs: one in the superior longitudinal fasciculus, one in the inferior longitudinal fasciculus (Yeatman et al., 2012), one in the temporal lobe, and one inferior to the superior parietal lobule. Streamlines must also be principally vertical in orientation, using the same two-part criterion described above for the VOF. Streamlines are additionally required to overlap with the arcuate fasciculus, using the overlap procedure described above; except in this case, streamlines must have at least 30 nodes in voxels marked as arcuate fasciculus territory. Cleaning is performed on distance, with 5 cleaning rounds, a distance threshold of 4*σ*, and a length threshold of 4*σ*.

The TP (Bullock et al., 2019; Kamali, Sair, et al., 2014; Kamali, Flanders, et al., 2014; Wu et al., 2016) is defined using the same set of criteria as the pAF, with two differences. First, TP streamlines must pass through the ROI inferior to the superior parietal lobule in the temporo-parietal region, which is used as an exclusion ROI for the pAF. Second, the minimum required overlap with the Arcuate Fasciculus is only 20 voxels instead of 30.

We compare this new pipeline to the legacy version of the pyAFQ pipeline. In legacy versions of pyAFQ, the VOF was recognized using a simpler procedure. Rather than the seven hand-drawn ROIs and waypoint planes used in the current approach, this earlier version relied only on one endpoint ROI in the ventral visual stream. In this procedure, streamlines must have a minimum length of 25 mm and be posterior to the pAF without the sagittal projection. Streamlines are required to lie medial to the IFOF instead of the optic radiation. Cleaning is performed only on streamline orientations, with an orientation threshold of 3*σ* and 5 rounds. Because there were no sub-bundles, this VOF was shaped like a sheet, and so the standard distance-based AFQ cleaning procedure could not be performed.

The pAF definition in the legacy pyAFQ pipeline was the same as our current definition, except it included fewer exclusion ROIs, and therefore, in some subjects, included portions of the TP, inferior longitudinal fasciculus, and superior longitudinal fasciculus. It also included no requirement to be lateral to either the IFOF or optic radiations. The TP and pAF were not previously separated in pyAFQ.

### 2.4 Reliability and Specificity

We used the HCP and HBN datasets to quantify the reliability of the novel VOF recognition procedure, since these datasets have two test-retest sessions and two b-vector splits, respectively. Specifically, we quantified the test-retest reliability (TRR) of both the spatial extent of bundles and their tract profiles. To quantify the TRR of the spatial extent of bundles, we used the Dice coefficient, weighted by streamline count (wDSC) (Cousineau et al., 2017). For each subject and hemisphere, we computed wDSC between sessions for the legacy bundle definition and, separately, for each new sub-bundle, and tested whether the new procedure’s wDSC differed systematically from the legacy procedure’s using a two-sided Wilcoxon signed-rank test on the paired within-subject differences. For the TRR of tract profiles, we used the population discriminability (Wang et al., 2025). Discriminability is the probability that measurements are closer within a subject than between subjects,

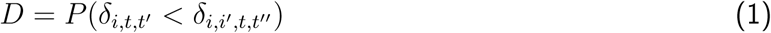

where *δ* is a distance between measurements, *i* ≠ *i*^′^ index subjects, and *t* ≠ *t*^′^ ≠ *t*^′′^ index sessions. Discriminability extends the intraclass correlation coefficient to multivariate measurements of arbitrary dimension and requires no parametric assumptions on their distribution.

For each bundle, hemisphere, and each of two diffusion metrics (FA and MD), we assembled the tract profiles into a set of measurements {*x_it_*}, where *x_it_* ∈ R*^p^* is the profile of subject *i* in session *t* sampled at *p* nodes, and computed the Euclidean distance matrix over all *n* × *k* subject–session measurements. Discriminability was then estimated as the fraction of comparisons in which a subject’s two sessions are closer to each other than either is to a measurement from a different subject,

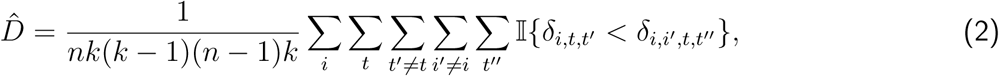

so that *D̂* = 0.5 under chance and *D̂* = 1 when every subject is nearer to themselves than to any other subject. We used the software package hyppo (HYPothesis Testing in PythOn, pronounced “Hippo”) to perform these calculations, specifically its two-sample discriminability test (Panda et al., 2020).

As a reference, we compared the new recognition procedure’s TRR to pyAFQ’s legacy VOF recognition procedure’s TRR. The legacy procedure is detailed in Section 2.3 and is similar to the procedure outlined in Yeatman (2014) (Yeatman et al., 2014). Since the new procedure produces multiple sub-bundles for the VOF and explicitly separates the pAF into pAF and TP, we compared *D*^^^ of new bundles against *D*^^^ for the legacy bundle it was split out of, computed on the same subjects and sessions. Significance was assessed using a permutation test with 10,000 Monte Carlo resamples of the subject labels. A fixed random seed (42) was used for all permutation tests to ensure reproducibility. For each combination of metric (FA, MD, or wDSC) and dataset, *p*-values (whether from the permutation-based discriminability test or the Wilcoxon signed-rank test) were corrected jointly across hemispheres and sub-bundles using the Holm correction at *α* = 0.05 (Holm, 1979). This resulted in 6 sets of corrections, one for each of the 3 metrics × 2 datasets, with 10 tests (5 sub-bundles × 2 hemispheres) corrected within each set.

Beyond reliability, we ask whether each VOF sub-bundle carries specific information. We compute discriminability for every ordered pair of bundles, treating a subject’s session-1 profile in bundle *j* and session-2 profile in bundle *i* as the two measurements of that subject. The diagonal of the resulting matrix is the test-retest reliability of bundle *i*; an off-diagonal entry is the extent to which a subject’s profile in one bundle identifies them in another, and is high only if the two bundles express individual differences in the same way. In other words, high off-diagonal discriminability indicates low specificity.

## 3 Results

We present our results in three parts. We first show the extent of the VOF, and how our bundle definitions span this sheet across three datasets of differing resolution. We then assess whether our new automated definitions of the VOF sub-bundles are reliable, and whether each carries specific information. Finally, we visualize where they have endpoints near distinct regions of the visual streams.

### 3.1 The VOF is a portion of a continuous sheet

First, we use the high-resolution NG7T data to visualize the extent of the continuous vertical sheet of fibers lateral to the optic radiations. Using Figure 3, we can follow the sheet from inferior to superior. At the most inferior slices, panels A, E, and I, the pAF, VOF sub-bundles, and EV streamlines fan out to connect to distinct regions of the ventral visual stream. Traveling superiorly, they coalesce into a thin but densely concentrated sheet just lateral to the optic radiations, visible in panels F and G. Panels J and K capture this same region in color FA, where the diffusion signal runs strongly along the superior/inferior axis (i.e., blue) — the vertically oriented portion of the VOF first identified in humans by Obersteiner in 1888 (Obersteiner, 1888). Note that this blue region can be punctuated by purple and turquoise regions, indicating crossing fibers, but is otherwise contiguous from the occipital pole to the arcuate fasciculus. Further superiorly still, in panels D, H, and L, the bundles disperse once again as they connect to the dorsal visual stream.

**Figure 3:**
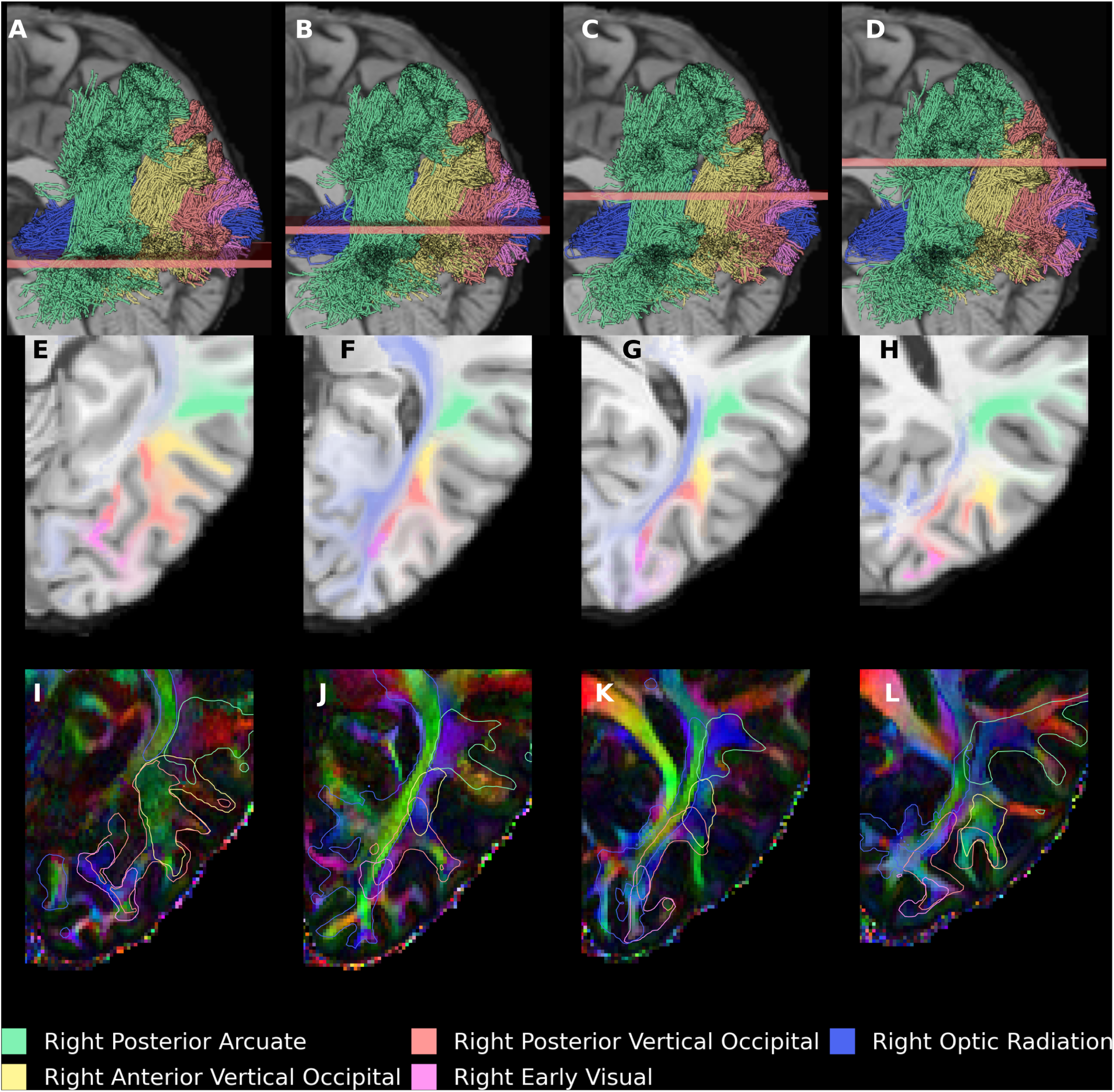
VOF Recognition in the subject with high-resolution NG7T data. Panels **(A-D)** show the right sagittal view, with red rectangles marking the slice locations below. Slices are 10 mm apart, from most inferior (A) to most superior (D). Panels **(E-H)** show axial T1w slices with a separate color for each bundle. Opacity scales with streamline density per voxel and saturates at 50% of the maximum for clarity. Panels **(I-L)** show the matching color FA slices (blue, vertical; green, longitudinal; red, medial/lateral), and each bundle is outlined at 1% of its maximum streamline density. The TP largely overlaps with the pAF, except in its most superior regions, and therefore is omitted for visual clarity.

Figure 4 shows the visual bundles of one subject each randomly chosen from HBN and HCP. By comparing this figure to Figure 3, we can see that across all three datasets, the automatically recognized bundles have similar spatial positions and extents. The lower-resolution HBN data, shown in panels F-J, does show gaps in the recognized bundles, particularly between the aVOF and pAF as they pass lateral to the optic radiations. We also noticed that the VOF sub-bundles can clump at the base of the gyri, a consequence of the limitations of tractography in lower-resolution data: this sheet of white matter is thicker medial to gyri and thinner medial to sulci. Note that these are HBN data split in half, so the angular resolution is reduced as well (see Section 2.1.2).

**Figure 4:**
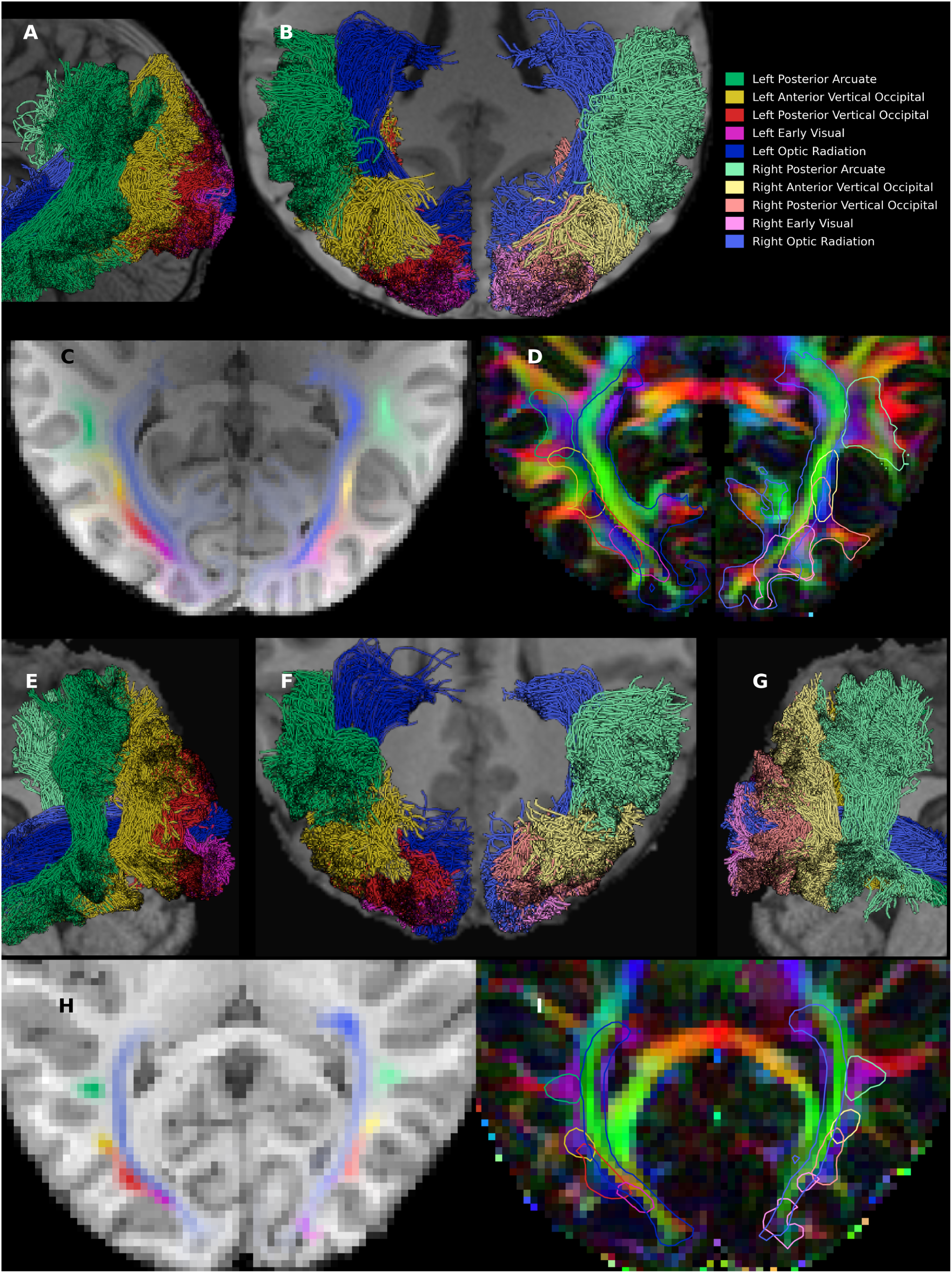
VOF Extent in HCP subject and HBN subject. HCP is shown as 3D views from the left **(A)** and superior **(B)** and as axial T1w **(C)** and color FA slices **(D)**. **(E-I)** show the HBN subject.

Finally, we compare our novel VOF definition to the legacy pyAFQ VOF definition in the same HCP subject in Figure 5. The legacy definition does not separate the TP from the pAF. It also fails to recover the full extent of the VOF sheet, capturing mainly what we now call the posterior VOF.

**Figure 5:**
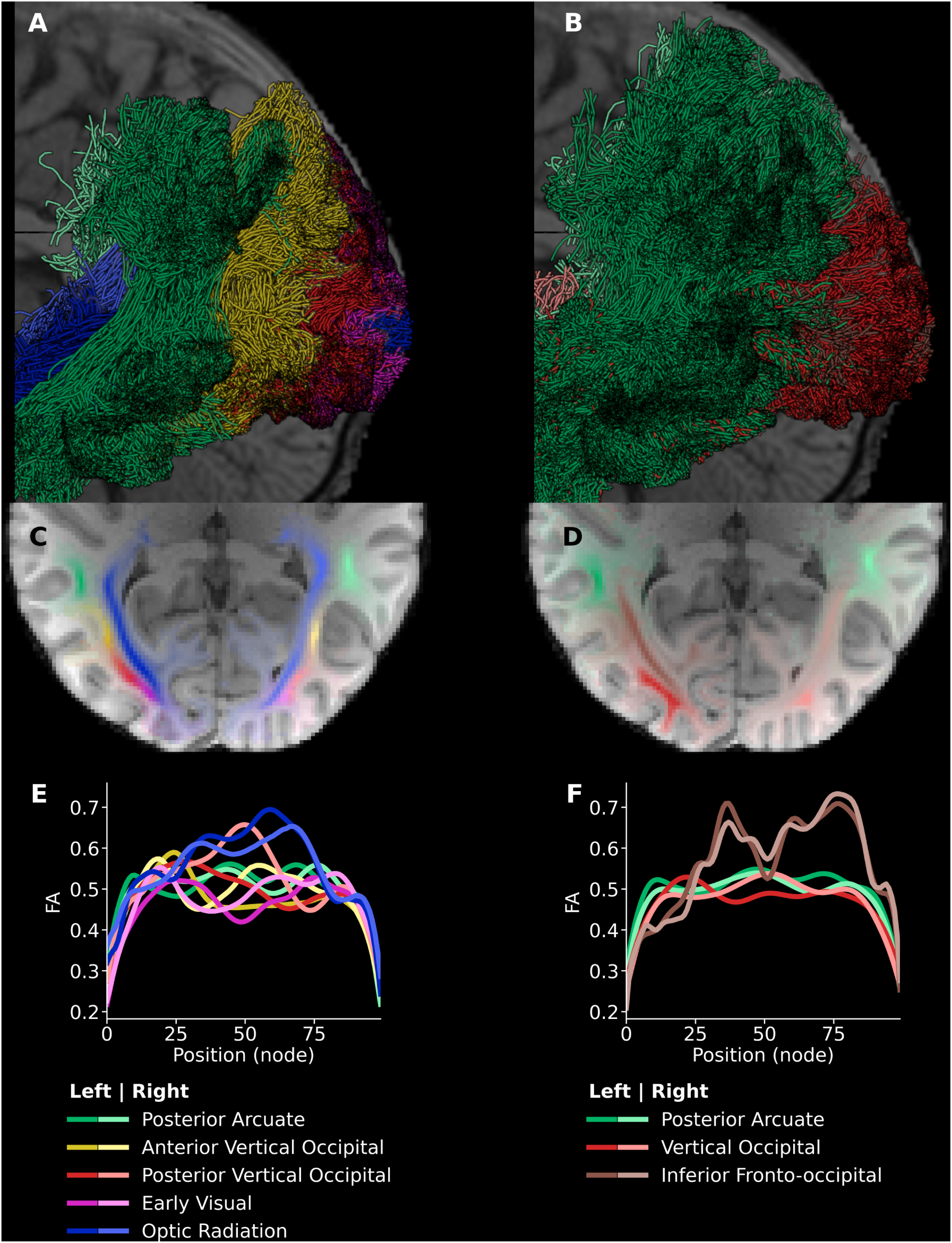
Comparison of new and legacy VOF pipelines in a single HCP subject. Left column: the new pipeline; right column: the legacy pipeline. **(A-B)** Sagittal view of the left-hemisphere bundles over the T1w image. **(C-D)** Streamline density of each bundle on an axial T1w slice through the posterior half of the brain. **(E-F)** FA tract profiles along each bundle.

### 3.2 New automated definitions of VOF sub-bundles are reliable and provide specific information

In HCP, all bundles were found in all subjects. In HBN, of the 100 randomly selected subjects, 95 subjects completed processing with all bundles found, while five subjects failed to process the legacy pyAFQ VOF definition. These subjects were removed from this reliability and specificity analysis.

Figure 6 shows test-retest bundle discriminability and wDSC. Higher discriminability is desirable, reflecting a tract profile from one subject in one session being better able to identify that same subject in a second session, as distinct from other subjects. Both measures are high: all new bundles show discriminability above 0.8, and all show wDSC above 0.9. This is likely due to the large number of streamlines used in the tractography, which allows even bundles that are difficult to track to be adequately sampled.

**Figure 6:**
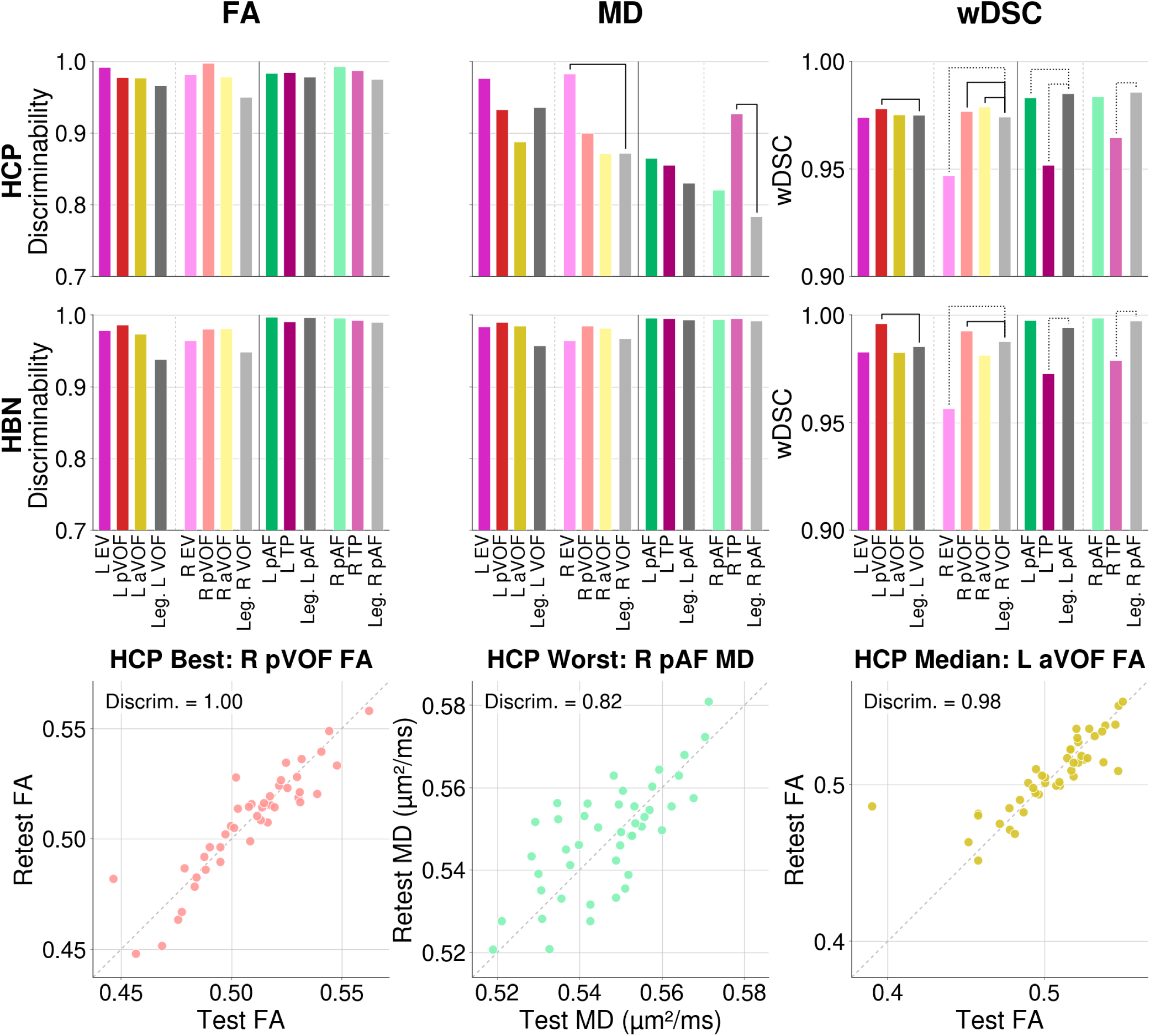
Discriminability and wDSC of the novel pipeline. In the top two rows, rows indicate the dataset and columns indicate the metric: the first two columns show discriminability, while the last shows wDSC. Colors indicate the bundle, while gray shows the legacy bundles (“Leg.”). Each bundle’s discriminability and wDSC are compared to its respective legacy bundle’s discriminability and wDSC. Significant effects are shown with lines. Solid lines indicate the new technique is significantly higher, while dotted lines indicate the opposite. The bottom row shows test-retest scatter plots from the novel pipeline in HCP for the bundle and metric (FA or MD) with the highest (left), lowest (middle), and median (right) discriminability. Each dot shows one subject’s mean value along the bundle in the test and retest sessions, and the dashed line indicates identity. Discriminability values (inset, top left) were calculated from the full tract profiles rather than these means.

One might expect that splitting the VOF and pAF into parts would reduce test-retest reliability. However, comparing the new VOF sub-bundles to the legacy VOF bundle, and the new pAF and TP bundles to the legacy pAF bundle, we find that the discriminability of the tract profiles does not significantly decrease. In fact, it is higher for most bundles, and significantly higher for the right EV and TP MD, at least in the Human Connectome Project data. The picture for wDSC is more mixed, with some values significantly lower and others significantly higher. Notably, EV and TP show consistently lower wDSC relative to the other bundles, though still above 0.9.

We may also expect the VOF sub-bundle tract profiles to contain similar information, if they were split from what is essentially one uniform bundle. To quantify this, we calculate discriminability across sessions and bundles, shown in Figure 7. We include the arcuate fasciculus, pAF, and TP for comparison. We show results from FA for simplicity, as MD shows a similar pattern. The diagonal of each matrix shows the test-retest reliability of FA, so these numbers match those in Figure 6. The off-diagonals show how well a tract profile from a given tract in the first session can discriminate subjects in the second session using a different tract’s profile; tract profiles with high shared discriminability are more similar. The most similar tract profiles tend to come from the same bundle across hemispheres, for example, the right and left arcuate. However, sub-bundles like the left aVOF and left pVOF show low cross-discriminability despite being divided from the same underlying tract. This suggests that in previous analyses, where the VOF was summarized as a single tract profile, some unique information pertaining to its different portions was discarded. Another noticeable pattern is that the TP and pAF have high cross-discriminability with each other. These bundles share large spatial overlap, so their tract profiles are sampled from a similar white matter region.

**Figure 7:**
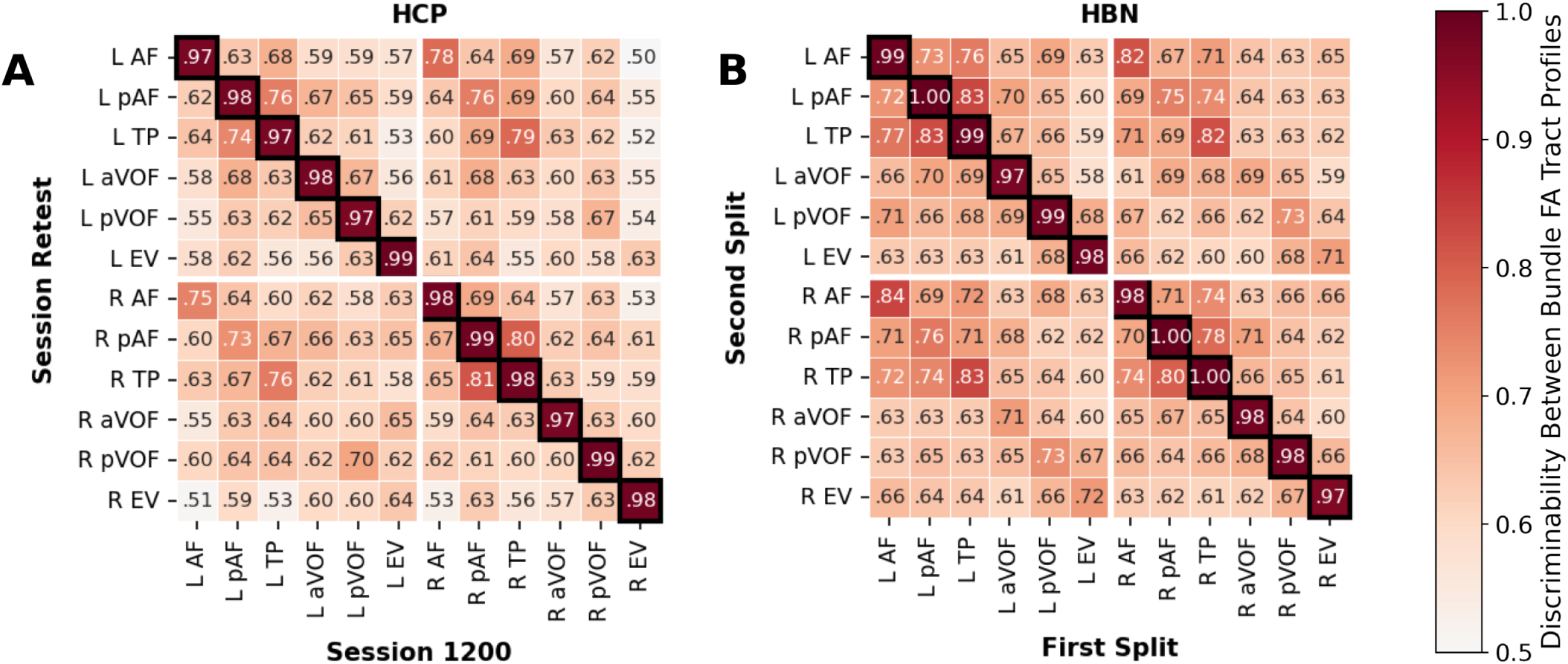
Novel bundle uniqueness. Discriminability across sessions and bundles of FA tract profiles. HCP is shown in **A,** and HBN is shown in **B.** Note that discriminability is bounded between 0.5 and 1.

### 3.3 Endpoint Analysis

Having defined sub-bundles that can be reliably segmented in white matter, we next ask how they correspond to retinotopically defined visual areas in cortex. We visualize this in Figure 8. In panels A and B, we can see where each sub-bundle has endpoints near the cortex, as well as their overlap, in example subjects from the NG7T and HCP datasets, respectively. In panel C, we see the average bundle endpoints across the 22 HCP test-retest subjects with retinotopic data. Sub-bundles do not show clear alignment with particular visual areas across subjects or datasets; however, rough patterns emerge. EV typically has endpoints near V1, V2, V3, and hV4. pVOF can also have endpoints near V3 and hV4, alongside LO1 and IPS0. The aVOF primarily has endpoints near higher visual areas (such as IPS0) and areas anterior to retinotopic areas delineated in this study.

**Figure 8:**
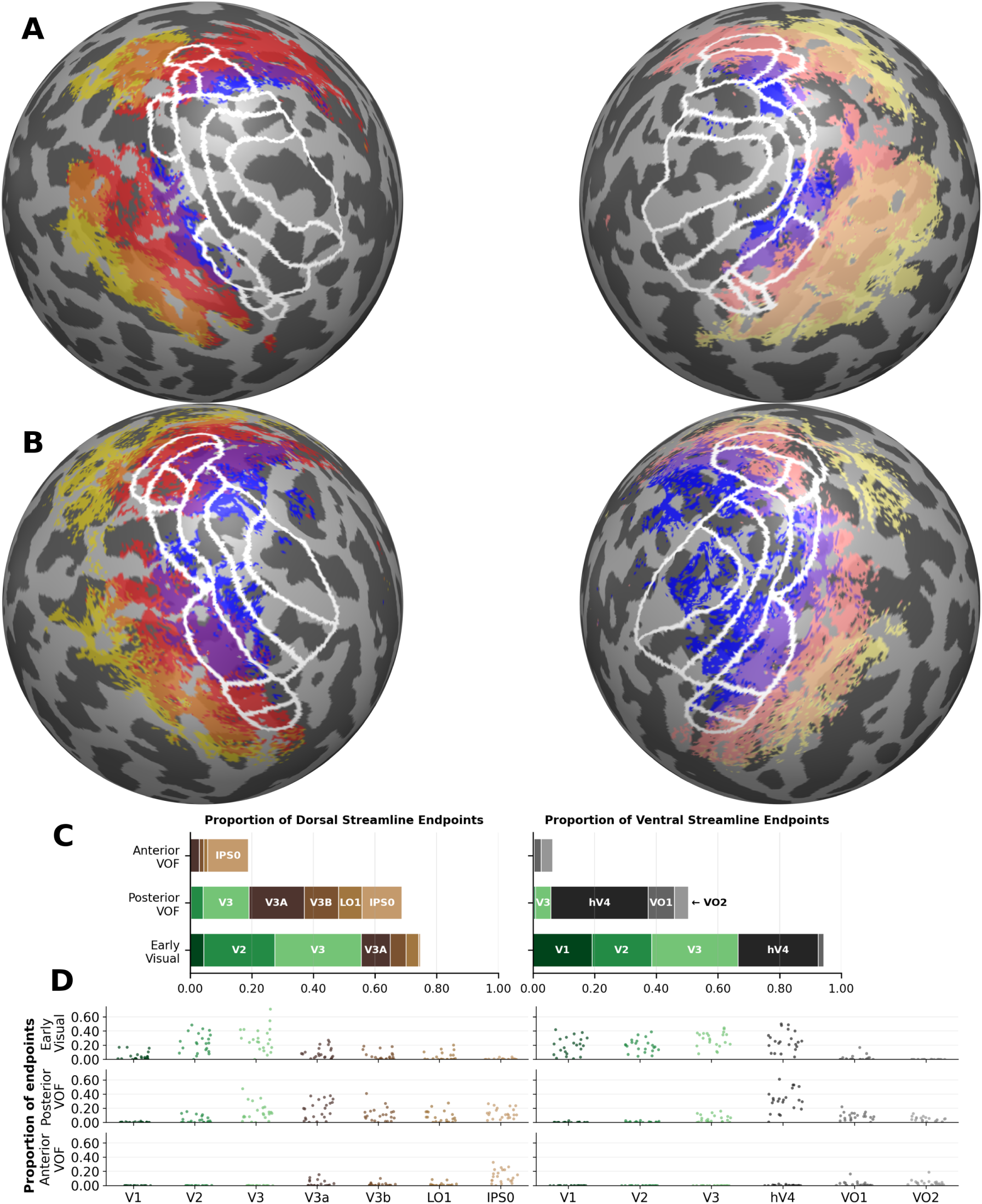
VOF Endpoint Distributions. **A, B:** Streamline endpoints in example subjects (**A**, NG7T; **B**, HCP subject from Figure 4), projected to the nearest GWI vertex and shown where at least two streamlines from a bundle are assigned. Colors as in previous figures; EV in blue. **C**: Mean fraction of cortical endpoints per ROI across HCP subjects (hemispheres pooled; endpoints assigned to the nearest ROI within 3 mm). **D**: Fraction of cortical endpoints per ROI for each HCP subject, by bundle (top, EV; middle, pVOF; bottom, aVOF).

## 4 Discussion

We developed an automated procedure to delineate and quantify tissue properties of the VOF in dMRI data, alongside the pAF and TP. To make analysis of the VOF more practical, we divided it into two sub-bundles: anterior (aVOF) and posterior (pVOF). Ideally, definitions of tracts and their sub-bundles should follow the natural divisions of the white matter: a good definition cuts nature at its joints. However, the variety of definitions of the VOF in previous papers demonstrates that there is disagreement about where such a natural division lies (Jitsuishi et al., 2020; Schurr et al., 2019; Takemura et al., 2016; Yeatman et al., 2014). We have not resolved this disagreement here, and based on the evidence, this disagreement will not be resolved by better tractography or higher-resolution diffusion MRI. This is because there is no clear separation to place the boundary. Our approach instead naturally arises from the observation (Figures 3 and 4) that the VOF does not conform to a classic “stem, spray, extreme periphery” structure (Makris et al., 1997) that is assumed in most tractometry pipelines. Instead, much like the corpus callosum, which is often divided into several sub-divisions for the purpose of tractometry, it is a long continuous structure. This observation is not new, of course – matching Curran’s 1909 description of the VOF as “a broad vertical bundle about half an inch in depth and extending in width from the pole of the occipital lobe to the arcuate fibers” (Curran, 1909, p. 656) – but its practical implications have gone unaddressed. An important aspect of our bundle definitions is that they cover the full anterior-posterior extent of the VOF, from the pAF anteriorly to the EV posteriorly. On the other hand, due to the continuous nature of the sheet, the boundaries between the aVOF, pVOF, and EV are arbitrary — we chose them so that the sub-bundles would be of roughly equal size and could be reliably identified across datasets. The pAF/aVOF boundary was chosen to be consistent with previous definitions (Catani et al., 2005; Weiner et al., 2016).

Despite these arbitrary boundaries, we show that the different sub-bundles of the VOF exhibit partially distinct information: a subject’s aVOF profile does not identify them from their pVOF profile, and the tissue properties of the sub-bundles do not highly correlate (Figure 7). These results may indicate that while the anterior and posterior parts of the VOF are part of the same contiguous sheet, they are distinct in terms of their tissue properties. How these distinct properties between sub-bundles relate to hierarchical cortical processing remains an interesting open question. From a functional point of view, there is no reason to expect uniformity across bundles, as anterior and posterior parts of the dorsal and ventral visual cortex predominantly represent different types of information; in general, the posterior part is often characterized as a mosaic of visual field maps (Wandell & Winawer, 2011), while the anterior part is often characterized as functional specialization for specific categories of stimuli, such as faces (Grill-Spector et al., 2017) and words (Yeatman & White, 2021). For this reason, anterior and posterior parts of the VOF have often been discussed in the context of signal integration across visual field maps (Takemura et al., 2016) and reading (Yeatman et al., 2013), respectively. Our endpoint analysis in Figure 8 shows that anterior and posterior VOF identified in this study roughly correspond to this functional distinction, since posterior VOF has endpoints near dorsal and ventral visual field maps (V3A/V3B dorsally, hV4 ventrally) whereas ventral VOF has endpoints near cortical regions anterior to visual field maps delineated in this study. While this result is encouraging, we note that a primary objective of this study is to propose automated identification of sub-bundles to improve robustness of VOF tractometry, rather than to propose new anatomical and functional concepts.

Furthermore, we demonstrate that these sub-bundles have very high test-retest reliability with weighted Dice coefficients between test and retest measurements exceeding 0.95 both in high-quality adult data (HCP) and in heterogeneous pediatric data (HBN; see Figure 6). We note that while HCP measurements are truly test-retest measurements conducted on separate sessions, the high TRR in HBN needs to be interpreted with caution, because test and retest were artificially generated by splitting one series of data into two sets of volumes. These sets of volumes also share a b=0 measurement, because the HBN protocol provided only one such volume.

If the white matter anatomy offers no clear boundaries, perhaps functional differences should guide sub-bundle boundaries. Specifically, one could imagine defining sub-bundles by their cortical terminations, using retinotopically defined and functionally selective regions of interest in the occipital, ventral temporal, and posterior parietal cortex (Meisler et al., 2024). However, retinotopic mapping and functional localizer information are not measured in most datasets, making this approach impractical for many investigations. Furthermore, our endpoint analysis (Figure 8) shows that even where it is available, the correspondence between visual areas and sub-bundles divided in the core white matter is loose and varies across subjects. This is unsurprising given the limitations of tractography (Maier-Hein et al., 2017), particularly near the GWI (Reveley et al., 2015). Overall, aligning functional parcellations of cortex with tractography-derived subdivisions of white matter remains an open problem. For the VOF, we ultimately divided the VOF using reference clusters from the ORG800 atlas (Zhang et al., 2018), chosen so that the sub-bundles would be of comparable size and recoverable across datasets of different quality. To limit the bias that can arise from using streamline clusters as templates, they are used to assign streamlines to sub-bundles but never serve as inclusion or exclusion criteria.

In addition, we refined in this work the boundaries of the VOF by requiring that it lie posterior to the pAF and lateral to the optic radiations. This trades one problem for another: the pAF and OR are of course also tractography-derived objects, so their position — and with it the anterior and lateral boundaries of the VOF — depends on the tractography algorithm, the resolution of the data, and the segmentation parameters. We accepted this dependence in the case of the pAF (Catani et al., 2005; Curran, 1909; Yeatman et al., 2014) and the OR (Sherbondy et al., 2008) because they are already standard.

The reliable delineation of these sub-bundles was made possible by recent advances in the tractography software ecosystem (Kruper, Bisson, et al., 2025; Kruper, Richie-Halford, et al., 2025; Kruper & Rokem, 2026). Specifically, batched streamline generation and filtering, built on the TRX file format (Rheault et al., 2022), allow much larger streamline counts to be used while keeping processing times short, even on laptops. Higher streamline counts matter in two ways: smaller bundles can be recognized reliably, and larger bundles become better anatomical anchors when other bundles are filtered against them. When starting from a whole-brain tractography, complete and reliable delineation of the VOF across datasets can require tens of millions of initial streamlines. With batching, these streamlines can now be generated in minutes, and the full pipeline can run in a few hours. Because TRX supports batched processing, memory use can be controlled by lowering the batch size. As a result, complete and reliable VOF delineation is feasible on an everyday laptop.

The procedure for delineating these novel groups of tracts and sub-bundles is implemented in pyAFQ, a widely used open-source Python-based software (https://tractometry.org/pyAFQ). Using pyAFQ, the definitions used here should be easy to use on a wide range of datasets. Taken together, these advancements should mitigate future discrepancies between VOF extents and definitions across investigations.

## Ethics

This study used publicly available, de-identified data from the Human Connectome Project and the Healthy Brain Network, both of which were collected under institutional review board approval. The NG7T participant gave written informed consent, and all procedures were approved by the Committee for the Protection of Human Subjects at the University of California, Berkeley.

## Data and Code Availability

The automated VOF, pAF, TP, and EV bundle definitions are implemented in pyAFQ (https://tractometry.org/pyAFQ, source code at https://github.com/tractometry/pyAFQ). Scripts to reproduce the processing, statistical analyses, and figures are available at https://github.com/36000/vof_paper.

HCP test-retest dMRI data are available from the Human Connectome Project (https://db.humanconnectome.org) under the WU-Minn HCP Open Access Data Use Terms. HBN dMRI data are available from the Child Mind Institute (https://fcon_1000.projects.nitrc.org/indi/cmi_healthy_brain_network/) under its data use agreement, with preprocessed derivatives available via HBN-POD2 (Richie-Halford et al., 2022).

The retinotopic mapping delineations will be made publicly available upon acceptance. The NG7T participant is part of an ongoing study, and the data will be made available upon publication of the primary dataset; all statistical analyses in this manuscript rely exclusively on the publicly available HCP and HBN datasets.

## Author Contributions

J.K.: Conceptualization, software, methodology, analysis, and writing (original draft). N.C.B. and J.W.: Retinotopic analysis and writing (review & editing). M.V.d.O.C., A.V., O.K., E.W., A.B., and D.F.: NexGen 7T data collection and writing (review & editing). J.Y.: Conceptualization and writing (review & editing). H.T. and A.R.: Conceptualization, methodology, supervision, funding acquisition, and writing (original draft, review & editing).

## Declaration of the use of AI

During the preparation of this work, the authors used Claude (Anthropic) and Gemini (Google) to assist with writing and refining plotting and visualization code, organizing the accompanying code repository, and editing and formatting manuscript text. Study conceptualization, methodology, data processing, statistical analysis, and scientific interpretation were conducted by the authors. After using these tools, the authors reviewed, verified, and edited all AI-assisted code and text as needed and take full responsibility for the content of the publication.

## References

Alexander, L. M., Escalera, J., Ai, L., Andreotti, C., Febre, K., Mangone, A., Vega-Potler, N., Langer, N., Alexander, A., Kovacs, M., et al. (2017). An open resource for transdiagnostic research in pediatric mental health and learning disorders. Scientific data, 4 (1), 170181.

Andersson, J. L., Graham, M. S., Zsoldos, E., & Sotiropoulos, S. N. (2016). Incorporating outlier detection and replacement into a non-parametric framework for movement and distortion correction of diffusion mr images. Neuroimage, 141, 556–572.

Andersson, J. L., Skare, S., & Ashburner, J. (2003). How to correct susceptibility distortions in spin-echo echo-planar images: Application to diffusion tensor imaging. Neuroimage, 20 (2), 870–888.

Andersson, J. L., & Sotiropoulos, S. N. (2016). An integrated approach to correction for off-resonance effects and subject movement in diffusion mr imaging. Neuroimage, 125, 1063–1078.

Auerbach, E. J., Xu, J., Yacoub, E., Moeller, S., & Uğurbil, K. (2013). Multiband accelerated spin-echo echo planar imaging with reduced peak RF power using time-shifted RF pulses. Magnetic Resonance in Medicine, 69 (5), 1261–1267. 10.1002/mrm.24719

Avants, B. B., Epstein, C. L., Grossman, M., & Gee, J. C. (2008). Symmetric diffeomorphic image registration with cross-correlation: Evaluating automated labeling of elderly and neurodegenerative brain. Medical image analysis, 12 (1), 26–41.

Bammer, R., Markl, M., Barnett, A., Acar, B., Alley, M., Pelc, N., Glover, G., & Moseley, M. (2003). Analysis and generalized correction of the effect of spatial gradient field distortions in diffusion-weighted imaging. Magnetic Resonance in Medicine: An Official Journal of the International Society for Magnetic Resonance in Medicine, 50 (3), 560–569.

Basser, P. J., Mattiello, J., & LeBihan, D. (1994). Mr diffusion tensor spectroscopy and imaging. Biophysical journal, 66 (1), 259–267.

Benson, N. C., Jamison, K. W., Arcaro, M. J., Vu, A. T., Glasser, M. F., Coalson, T. S., Van Essen, D. C., Yacoub, E., Ugurbil, K., Winawer, J., et al. (2018). The human connectome project 7 tesla retinotopy dataset: Description and population receptive field analysis. Journal of vision, 18 (13), 23–23.

Benson, N. C., & Winawer, J. (2018). Bayesian analysis of retinotopic maps. elife, 7, e40224.

Benson, N. C., & Winawer, J. (2026). Functional visual area labels [Unpublished raw data].

Benson, N. C., Yoon, J. M., Forenzo, D., Engel, S. A., Kay, K. N., & Winawer, J. (2022). Variability of the surface area of the v1, v2, and v3 maps in a large sample of human observers. The Journal of Neuroscience, 42 (46), 8629–8646.

Billot, B., Greve, D. N., Puonti, O., Thielscher, A., Van Leemput, K., Fischl, B., Dalca, A. V., & Iglesias, J. E. (2023). Synthseg: Segmentation of brain mri scans of any contrast and resolution without retraining. Medical Image Analysis, 86, 102789. 10.1016/j.media.2023.102789

Billot, B., Magdamo, C., Cheng, Y., Arnold, S. E., Das, S., & Iglesias, J. E. (2023). Robust machine learning segmentation for large-scale analysis of heterogeneous clinical brain mri datasets. Proceedings of the National Academy of Sciences, 120 (9), e2216399120.

Birnbaum, A. M., Buchwald, A., Turkeltaub, P., Jacks, A., Carr, G., Kannan, S., Huang, Y., Datta, A., Parra, L. C., & Hirsch, L. A. (2025). Full-head segmentation of MRI with abnormal brain anatomy: Model and data release. *Journal of medical imaging (Bellingham*, Wash.), 12 (5), 054001. 10.1117/1.JMI.12.5.054001

Bullock, D., Takemura, H., Caiafa, C. F., Kitchell, L., McPherson, B., Caron, B., & Pestilli, F. (2019). Associative white matter connecting the dorsal and ventral posterior human cortex. Brain structure and Function, 224 (8), 2631–2660.

Caruyer, E., Lenglet, C., Sapiro, G., & Deriche, R. (2013). Design of multishell sampling schemes with uniform coverage in diffusion mri. Magnetic resonance in medicine, 69 (6), 1534–1540.

Catani, M., Jones, D. K., & Ffytche, D. H. (2005). Perisylvian language networks of the human brain. Annals of Neurology: Official Journal of the American Neurological Association and the Child Neurology Society, 57 (1), 8–16.

Chandio, B. Q., Risacher, S. L., Pestilli, F., Bullock, D., Yeh, F.-C., Koudoro, S., Rokem, A., Harezlak, J., & Garyfallidis, E. (2020a). Bundle analytics, a computational framework for investigating the shapes and profiles of brain pathways across populations. Sci. Rep., 10 (1), 17149.

Chandio, B. Q., Risacher, S. L., Pestilli, F., Bullock, D., Yeh, F.-C., Koudoro, S., Rokem, A., Harezlak, J., & Garyfallidis, E. (2020b). Bundle analytics, a computational framework for investigating the shapes and profiles of brain pathways across populations. Scientific Reports, 10 (1), 17149. 10.1038/s41598-020-74054-4

Cieslak, M., Cook, P. A., He, X., Yeh, F.-C., Dhollander, T., Adebimpe, A., Aguirre, G. K., Bassett, D. S., Betzel, R. F., Bourque, J., et al. (2021). Qsiprep: An integrative platform for preprocessing and reconstructing diffusion mri data. Nature methods, 18 (7), 775–778.

Cousineau, M., Jodoin, P.-M., Garyfallidis, E., Côté, M.-A., Morency, F. C., Rozanski, V., Grand’Maison, M., Bedell, B. J., & Descoteaux, M. (2017). A test-retest study on parkinson’s ppmi dataset yields statistically significant white matter fascicles. NeuroImage: Clinical, 16, 222–233.

Curran, E. (1909). A new association fiber tract in the cerebrum with remarks on the fiber tract dissection method of studying the brain. Journal of Comparative Neurology and Psychology, 19 (6), 645–656.

Feinberg, D. A., Beckett, A. J. S., Vu, A. T., Stockmann, J., Huber, L., Ma, S., Ahn, S., Setsompop, K., Cao, X., Park, S., Liu, C., Wald, L. L., Polimeni, J. R., Mareyam, A., Gruber, B., Stirnberg, R., Liao, C., Yacoub, E., Davids, M., . . . Dietz, P. (2023). Next-generation MRI scanner designed for ultra-high-resolution human brain imaging at 7 tesla. Nat. Methods, 20 (12), 2048–2057.

Fischl, B. (2012). Freesurfer. Neuroimage, 62 (2), 774–781.

Fonov, V. S., Evans, A. C., McKinstry, R. C., Almli, C. R., & Collins, D. L. (2009). Unbiased nonlinear average age-appropriate brain templates from birth to adulthood. NeuroImage, 47, S102.

Garyfallidis, E., Brett, M., Amirbekian, B., Rokem, A., Van Der Walt, S., Descoteaux, M., Nimmo-Smith, I., & Contributors, D. (2014). Dipy, a library for the analysis of diffusion mri data. Frontiers in neuroinformatics, 8, 8.

Garyfallidis, E., Koudoro, S., Guaje, J., Côté, M.-A., Biswas, S., Reagan, D., Anousheh, N., Silva, F., Fox, G., & Contributors, F. (2021). Fury: Advanced scientific visualization. Journal of Open Source Software, 6 (64), 3384. 10.21105/joss.03384

Gerig, G., Gouttard, S., & Corouge, I. (2004). Analysis of brain white matter via fiber tract modeling. The 26th Annual International Conference of the IEEE Engineering in Medicine and Biology Society, 2, 4421–4424.

Glasser, M. F., Sotiropoulos, S. N., Wilson, J. A., Coalson, T. S., Fischl, B., Andersson, J. L., Xu, J., Jbabdi, S., Webster, M., Polimeni, J. R., et al. (2013). The minimal preprocessing pipelines for the human connectome project. Neuroimage, 80, 105–124.

Gorgolewski, K., Burns, C. D., Madison, C., Clark, D., Halchenko, Y. O., Waskom, M. L., & Ghosh, S. S. (2011). Nipype: A flexible, lightweight and extensible neuroimaging data processing framework in python. Frontiers in neuroinformatics, 5, 12318.

Greve, D. N., & Fischl, B. (2009). Accurate and robust brain image alignment using boundary-based registration. Neuroimage, 48 (1), 63–72.

Grill-Spector, K., Weiner, K. S., Kay, K., & Gomez, J. (2017). The functional neuroanatomy of human face perception. Annual review of vision science, 3, 167–196.

Hansen, K. A., Kay, K. N., & Gallant, J. L. (2007). Topographic organization in and near human visual area V4. Journal of Neuroscience, 27 (44), 11896–11911. 10.1523/JNEUROSCI.2991-07.2007

Holm, S. (1979). A simple sequentially rejective multiple test procedure. Scandinavian journal of statistics, 65–70.

Jenkinson, M., Beckmann, C. F., Behrens, T. E., Woolrich, M. W., & Smith, S. M. (2012). Fsl. Neuroimage, 62 (2), 782–790.

Jeurissen, B., Tournier, J.-D., Dhollander, T., Connelly, A., & Sijbers, J. (2014). Multi-tissue constrained spherical deconvolution for improved analysis of multi-shell diffusion mri data. NeuroImage, 103, 411–426.

Jezzard, P., & Balaban, R. S. (1995). Correction for geometric distortion in echo planar images from b0 field variations. Magnetic resonance in medicine, 34 (1), 65–73.

Jitsuishi, T., Hirono, S., Yamamoto, T., Kitajo, K., Iwadate, Y., & Yamaguchi, A. (2020). White matter dissection and structural connectivity of the human vertical occipital fasciculus to link vision-associated brain cortex. Scientific reports, 10 (1), 820.

Jones, D. K., Travis, A. R., Eden, G., Pierpaoli, C., & Basser, P. J. (2005). Pasta: Pointwise assessment of streamline tractography attributes. Magnetic Resonance in Medicine: An Official Journal of the International Society for Magnetic Resonance in Medicine, 53 (6), 1462–1467.

Kamali, A., Sair, H., Radmanesh, A., & Hasan, K. (2014). Decoding the superior parietal lobule connections of the superior longitudinal fasciculus/arcuate fasciculus in the human brain. Neuroscience, 277, 577–583.

Kamali, A., Flanders, A. E., Brody, J., Hunter, J. V., & Hasan, K. M. (2014). Tracing superior longitudinal fasciculus connectivity in the human brain using high resolution diffusion tensor tractography. Brain Structure and Function, 219 (1), 269–281.

Kaneko, T., Takemura, H., Pestilli, F., Silva, A. C., Ye, F. Q., & Leopold, D. A. (2020). Spatial organization of occipital white matter tracts in the common marmoset. Brain Structure and Function, 225 (4), 1313–1326.

Kay, K. N., Winawer, J., Mezer, A., & Wandell, B. A. (2013). Compressive spatial summation in human visual cortex. Journal of neurophysiology, 110 (2), 481–494.

Kruper, J., Bisson, M., Romero, J., Fatica, M., & Rokem, A. (2025). Gpu-accelerated diffusion mri tractography in dipy. International Society for Magnetic Resonance in Medicine. https://archive.ismrm.org/2025/4785_bKkDvtQEA.html

Kruper, J., Richie-Halford, A., Qiao, J., Gilmore, A., Chang, K., Grotheer, M., Roy, E., Caffarra, S., Gomez, T., Chou, S., Cieslak, M., Koudoro, S., Garyfallidis, E., Satterthwaite, T. D., Yeatman, J. D., & Rokem, A. (2025). A software ecosystem for brain tractometry processing, analysis, and insight. PLoS computational biology, 21 (8), e1013323. 10.1371/journal.pcbi.1013323

Kruper, J., & Rokem, A. (2026). Massively parallelized brain tractography using compute clusters, supercomputers, and graphics processing units. Imaging Neurosci. (Camb.), 4 (IMAG.a.1341), IMAG.a.1341.

Kruper, J., Yeatman, J. D., Richie-Halford, A., Bloom, D., Grotheer, M., Caffarra, S., Kiar, G., Karipidis, I. I., Roy, E., Chandio, B. Q., et al. (2021). Evaluating the reliability of human brain white matter tractometry. Aperture neuro, 1 (1), 10–52294.

Lam, S. K., Pitrou, A., & Seibert, S. (2015). Numba: A llvm-based python jit compiler. Proceedings of the Second Workshop on the LLVM Compiler Infrastructure in HPC, 1–6.

Lerma-Usabiaga, G., Liu, M., Paz-Alonso, P. M., & Wandell, B. A. (2023). Reproducible tract profiles 2 (rtp2) suite, from diffusion mri acquisition to clinical practice and research. Scientific Reports, 13 (1), 6010.

Maier-Hein, K. H., Neher, P. F., Houde, J.-C., Côté, M.-A., Garyfallidis, E., Zhong, J., Chamberland, M., Yeh, F.-C., Lin, Y.-C., Ji, Q., et al. (2017). The challenge of mapping the human connectome based on diffusion tractography. Nature communications, 8 (1), 1349.

Makris, N., Worth, A. J., Sorensen, A. G., Papadimitriou, G. M., Wu, O., Reese, T. G., Wedeen, V. J., Davis, T. L., Stakes, J. W., Caviness, V. S., Kaplan, E., Rosen, B. R., Pandya, D. N., & Kennedy, D. N. (1997). Morphometry of in vivo human white matter association pathways with diffusion-weighted magnetic resonance imaging. Ann. Neurol., 42 (6), 951–962.

Masoud, M., Hu, F., & Plis, S. (2023). Brainchop: In-browser mri volumetric segmentation and rendering. Journal of Open Source Software, 8 (83), 5098.

Meisler, S. L., Kubota, E., Grotheer, M., Gabrieli, J. D. E., & Grill-Spector, K. (2024). A practical guide for combining functional regions of interest and white matter bundles. Front. Neurosci., 18, 1385847.

Moeller, S., Yacoub, E., Olman, C. A., Auerbach, E. J., Strupp, J., Harel, N., & Uğurbil, K. (2010). Multiband multislice GE-EPI at 7 tesla, with 16-fold acceleration using partial parallel imaging with application to high spatial and temporal whole-brain fMRI. Magnetic Resonance in Medicine, 63 (5), 1144–1153. 10.1002/mrm.22361

Mori, S., & Zhang, J. (2006). Principles of diffusion tensor imaging and its applications to basic neuro-science research. Neuron, 51 (5), 527–539.

Neto Henriques, R. (2018). Advanced methods for diffusion mri data analysis and their application to the healthy ageing brain [Doctoral dissertation, University of Cambridge].

Norton, I., Essayed, W. I., Zhang, F., Pujol, S., Yarmarkovich, A., Golby, A. J., Kindlmann, G., Wasser-mann, D., Estepar, R. S. J., Rathi, Y., et al. (2017). Slicerdmri: Open source diffusion mri software for brain cancer research. Cancer research, 77 (21), e101–e103.

Obersteiner, H. (1888). Anleitung beim studium des baues der nervösen centralorgane im gesunden und kranken zustande. Toeplitz & Deuticke.

O’Donnell, L. J., & Westin, C.-F. (2007). Automatic tractography segmentation using a high-dimensional white matter atlas. IEEE transactions on medical imaging, 26 (11), 1562–1575.

Panda, S., Palaniappan, S., Xiong, J., Bridgeford, E. W., Mehta, R., Shen, C., & Vogelstein, J. T. (2020). Hyppo: A comprehensive multivariate hypothesis testing python package.

Poirier, C., & Descoteaux, M. (2024). A unified filtering method for estimating asymmetric orientation distribution functions. NeuroImage, 287, 120516.

Polimeni, J. R., Bhat, H., Witzel, T., Benner, T., Feiweier, T., Inati, S. J., Renvall, V., Heberlein, K., & Wald, L. L. (2016). Reducing sensitivity losses due to respiration and motion in accelerated echo planar imaging by reordering the autocalibration data acquisition. Magnetic Resonance in Medicine, 75 (2), 665–679. 10.1002/mrm.25628

Renauld, E., Boré, A., Poirier, C., Valcourt-Caron, A., Karan, P., Théberge, A., Théaud, G., Edde, M., Poulin, P., Girard, G., et al. (2026). Tractography analysis with the scilpy toolbox. Aperture Neuro, 6.

Reuter, M., Rosas, H. D., & Fischl, B. (2010). Highly accurate inverse consistent registration: A robust approach. Neuroimage, 53 (4), 1181–1196.

Reveley, C., Seth, A. K., Pierpaoli, C., Silva, A. C., Yu, D., Saunders, R. C., Leopold, D. A., & Ye, F. Q. (2015). Superficial white matter fiber systems impede detection of long-range cortical connections in diffusion mr tractography. Proceedings of the National Academy of Sciences, 112 (21), E2820–E2828.

Rheault, F., Hayot-Sasson, V., Smith, R. E., Rorden, C., Tournier, J.-D., Garyfallidis, E., Yeh, F.-C., Markiewicz, C. J., Brett, M., Jeurissen, B., Taylor, P. A., Aydogan, D. B., Pisner, D. A., Koudoro, S., Hayashi, S., Haehn, D., Pieper, S., Bullock, D., Olivetti, E., . . . Rokem, A. (2022). TRX: A community-oriented tractography file format.

Richie-Halford, A., Cieslak, M., Ai, L., Caffarra, S., Covitz, S., Franco, A. R., Karipidis, I. I., Kruper, J., Milham, M., Avelar-Pereira, B., Roy, E., Sydnor, V. J., Yeatman, J. D., The Fibr Community Science Consortium, Satterthwaite, T. D., & Rokem, A. (2022). An analysis-ready and quality controlled resource for pediatric brain white-matter research. Scientific data, 9 (1), 616.

Rokem, A., Takemura, H., Bock, A. S., Scherf, K. S., Behrmann, M., Wandell, B. A., Fine, I., Bridge, H., & Pestilli, F. (2017). The visual white matter: The application of diffusion mri and fiber tractography to vision science. Journal of Vision, 17 (2), 4–4.

Rolls, E. T., Huang, C.-C., Lin, C.-P., Feng, J., & Joliot, M. (2020). Automated anatomical labelling atlas 3. Neuroimage, 206, 116189.

Schilling, K. G., Rheault, F., Petit, L., Hansen, C. B., Nath, V., Yeh, F.-C., Girard, G., Barakovic, M., Rafael-Patino, J., Yu, T., et al. (2021). Tractography dissection variability: What happens when 42 groups dissect 14 white matter bundles on the same dataset? NeuroImage, 243, 118502.

Schurr, R., Filo, S., & Mezer, A. A. (2019). Tractography delineation of the vertical occipital fasciculus using quantitative t1 mapping. Neuroimage, 202, 116121.

Sherbondy, A. J., Dougherty, R. F., Napel, S., & Wandell, B. A. (2008). Identifying the human optic radiation using diffusion imaging and fiber tractography. Journal of Vision, 8 (10), 12.1–11. 10.1167/8.10.12

Smith, R. E., Tournier, J.-D., Calamante, F., & Connelly, A. (2012). Anatomically-constrained tractography: Improved diffusion mri streamlines tractography through effective use of anatomical information. Neuroimage, 62 (3), 1924–1938.

Smith, S. M., Jenkinson, M., Woolrich, M. W., Beckmann, C. F., Behrens, T. E., Johansen-Berg, H., Bannister, P. R., De Luca, M., Drobnjak, I., Flitney, D. E., et al. (2004). Advances in functional and structural mr image analysis and implementation as fsl. Neuroimage, 23, S208–S219.

Sotiropoulos, S. N., Jbabdi, S., Xu, J., Andersson, J. L., Moeller, S., Auerbach, E. J., Glasser, M. F., Hernandez, M., Sapiro, G., Jenkinson, M., et al. (2013). Advances in diffusion mri acquisition and processing in the human connectome project. Neuroimage, 80, 125–143.

Stefanidou, G., Christoglou, P., & Kogias, E. (2026). What do we know about the vertical occipital fasciculus? a systematic review. Brain Structure and Function, 231 (5), 78.

Takemura, H., Kaneko, T., Sherwood, C. C., Johnson, G. A., Axer, M., Hecht, E. E., Ye, F. Q., & Leopold, D. A. (2024). A prominent vertical occipital white matter fasciculus unique to primate brains. Current Biology, 34 (16), 3632–3643.

Takemura, H., Kruper, J. A., Miyata, T., & Rokem, A. (2024). Tractometry of human visual white matter pathways in health and disease. Magnetic Resonance in Medical Sciences, 23 (3), 316–340.

Takemura, H., Rokem, A., Winawer, J., Yeatman, J. D., Wandell, B. A., & Pestilli, F. (2016). A major human white matter pathway between dorsal and ventral visual cortex. Cerebral cortex, 26 (5), 2205–2214.

Tournier, J.-D., Calamante, F., & Connelly, A. (2007). Robust determination of the fibre orientation distribution in diffusion mri: Non-negativity constrained super-resolved spherical deconvolution. Neuroimage, 35 (4), 1459–1472.

Trzęsiok, A., Kostur, M., Gandor, T., & Mattone, T. (2026, October 2). K3D-jupyter (Version 3.1.2). 10.5281/zenodo.3247652

Tustison, N. J., Avants, B. B., Cook, P. A., Zheng, Y., Egan, A., Yushkevich, P. A., & Gee, J. C. (2010). N4itk: Improved n3 bias correction. IEEE transactions on medical imaging, 29 (6), 1310–1320.

Veraart, J., Novikov, D. S., Christiaens, D., Ades-Aron, B., Sijbers, J., & Fieremans, E. (2016). Denoising of diffusion mri using random matrix theory. Neuroimage, 142, 394–406.

Vu, A. T., Avram, A. V., Walker, E., Schilling, K. G., Magdoom, K. N., Beckett, A. J., Bunge, S., Basser, P. J., & Feinberg, D. A. (2025). Acquisition optimization of ultra-high resolution diffusion mri for the next-generation 7t scanner. Paper presented 2025 ISMRM & ISMRT annual meeting, 2025/5/10–2025/5/15, Honolulu, Hawaii, USA, 2152.

Wandell, B. A. (2016). Clarifying human white matter. Annual review of neuroscience, 39 (1), 103–128.

Wandell, B. A., & Winawer, J. (2011). Imaging retinotopic maps in the human brain. Vision research, 51 (7), 718–737.

Wang, Z., Bridgeford, E., Wang, S., Vogelstein, J. T., & Caffo, B. (2025). Statistical analysis of data repeatability measures. International Statistical Review, 93 (3), 517–543.

Weiner, K. S., Yeatman, J. D., & Wandell, B. A. (2016). The posterior arcuate fasciculus and the vertical occipital fasciculus. Cortex; a journal devoted to the study of the nervous system and behavior, 97, 274.

Wu, Y., Sun, D., Wang, Y., Wang, Y., & Wang, Y. (2016). Tracing short connections of the temporo-parieto-occipital region in the human brain using diffusion spectrum imaging and fiber dissection. Brain research, 1646, 152–159.

Yeatman, J. D., Dougherty, R. F., Myall, N. J., Wandell, B. A., & Feldman, H. M. (2012). Tract profiles of white matter properties: Automating fiber-tract quantification. PloS one, 7 (11), e49790.

Yeatman, J. D., Rauschecker, A. M., & Wandell, B. A. (2013). Anatomy of the visual word form area: Adjacent cortical circuits and long-range white matter connections. Brain and language, 125 (2), 146–155.

Yeatman, J. D., Weiner, K. S., Pestilli, F., Rokem, A., Mezer, A., & Wandell, B. A. (2014). The vertical occipital fasciculus: A century of controversy resolved by in vivo measurements. Proceedings of the National Academy of Sciences, 111 (48), E5214–E5223.

Yeatman, J. D., & White, A. L. (2021). Reading: The confluence of vision and language. Annual review of vision science, 7 (1), 487–517.

Yendiki, A., Panneck, P., Srinivasan, P., Stevens, A., Zöllei, L., Augustinack, J., Wang, R., Salat, D., Ehrlich, S., Behrens, T., et al. (2011). Automated probabilistic reconstruction of white-matter pathways in health and disease using an atlas of the underlying anatomy. Frontiers in neuroinfor-matics, 5, 23.

Zhang, F., Noh, T., Juvekar, P., Frisken, S. F., Rigolo, L., Norton, I., Kapur, T., Pujol, S., Wells III, W., Yarmarkovich, A., et al. (2020). Slicerdmri: Diffusion mri and tractography research software for brain cancer surgery planning and visualization. JCO clinical cancer informatics, 4, 299–309.

Zhang, F., Wu, Y., Norton, I., Rigolo, L., Rathi, Y., Makris, N., & O’Donnell, L. J. (2018). An anatomically curated fiber clustering white matter atlas for consistent white matter tract parcellation across the lifespan. Neuroimage, 179, 429–447.

